# Preclinical Compton Imaging and Uncertainty Quantification using a Gaussian Process Prior

**DOI:** 10.64898/2026.11.26.769541

**Authors:** Oscar H. Matousek, Jaewon Lee, Biswajit Das, Javier Caravaca, Kai Vetter

## Abstract

*α*-particle radiopharmaceutical therapy with ^225^Ac is a promising cancer treatment modality for which developmental radiopharmaceuticals need to be evaluated in preclinical small-animal experiments. Due to the extremely low injected activities in *α* therapies, Compton imaging has been proposed as an alternative high-sensitivity modality to directly image the *γ* rays emitted by ^225^Ac’s progeny. However, conventional Compton imaging is prone to noise overfitting. We present a Bayesian reconstruction algorithm which we evaluate by imaging ^213^Bi’s 440.5 keV *γ* ray using a high-purity germanium Compton camera. This includes a new model for Compton event responses that incorporates the camera’s energy and position resolutions to model the changing near-field angular resolution, an experimental sensitivity map, and a Gaussian Process Prior. Hyperparameters are experimentally measured, physically justified, or data-driven to achieve reproducible results. Additionally, we propose image uncertainty quantification methods: the Laplace Approximation and preconditioned Crank-Nicolson Markov Chain Monte Carlo. We compare these algorithms to Maximum-Likelihood Expectation-Maximization by imaging two test phantoms. We image a mini-Derenzo phantom to demonstrate sub-3 mm spatial resolution and superior rod resolvability using the Gaussian Process Prior, which improves the mean rod peak-to-valley ratio from 3.71 to 15.77 and a separation figure-of-merit from 1.77 to 2.44. We also image a mouse phantom to demonstrate accurate quantitative imaging and uncertainty quantification, showing that the activity recovery coefficient deviation from unity improved from 0.145 to 0.120 when using the Gaussian Process Prior. These methods are transferable to other cameras or photon energies that enable Compton imaging.

## 1. Introduction

There is growing clinical interest in *α*-particle radiopharmaceutical therapy (RPT) for many cancer treatments. In RPT, a radioisotope is bound to a tumor-targeting vector which preferentially attaches to cancerous cells (1). *α*-particle-emitting radioisotopes are of particular interest, as the short range of *α* particles means that cellular damage is highly localized. A particularly promising candidate radioisotope is ^225^Ac, as its relatively long half-life (9.92 days) is well suited for generation, chelation to the targeting vector, and target accumulation, and ^225^Ac has seen clinical success using prostate-specific membrane antigen (PSMA) targeting (2, 3). However, the recoil energy following the *α* decay is sufficient to cause daughter nuclei to detach from the chelating agent and so they may migrate out of tumors, which can be highly toxic to surrounding healthy tissue (4). As the efficacy of cancer treatments is typically limited by the toxicity they deliver to healthy tissues, it is important to understand ^225^Ac-RPT’s pharmacokinetics (5). For this purpose, imaging the 440.5 keV *γ* ray from ^213^Bi, which is ^225^Ac’s longest-lived *α*-emitting daughter and has a half-life of 45.6 min, is of particular interest.

Small animal experiments are typically employed before clinical trials to study potential therapies. Preclinical imaging brings unique challenges due to the smaller size of the subject, which requires mm-scale image resolution. Additionally, due to the high linear energy transfer of *α* particles, orders of magnitude less activity is injected (<20 kBq) compared to other nuclear imaging scenarios, resulting in a low emission rate of imageable photons that necessitates a highly sensitive imaging system (6). State-of-the-art preclinical Single Photon Emission Computed Tomography (SPECT) struggles to balance sensitivity and signal-to-noise ratio (SNR) for higher-energy photons (7–10). We and others have proposed Compton imaging for ^213^Bi’s 440.5 keV *γ* ray, as the angular resolution of Compton cameras improves with increasing *γ*-ray energy and the absence of a collimator provides high sensitivity (11–14).

Previously, we used the Compact Compton Imager (CCI-2, Section 2.A) to image ^225^Ac-filled microsphere phantoms and ex vivo mice using the 440.5 keV ^213^Bi *γ* ray (12). We used total-variation maximum *a posteriori* expectation-maximization (TV MAP-EM) reconstruction and estimated the relative activity concentration in relevant features using a post-reconstruction calibration. The calibration factor was determined by imaging a test phantom (12). In this paper, we evaluate a new algorithm that uses a more accurate model for Compton event responses, an experimentally measured system sensitivity, and a Gaussian Process Prior (GPP).

The GPP was proposed in (15) and shown to enhance image quality when compared to Maximum-Likelihood Expectation-Maximization (ML-EM). It also enables uncertainty quantification via the Laplace Approximation (LA) and preconditioned Crank-Nicolson Markov Chain Monte Carlo (pCN-MCMC), which cannot be effectively applied to ML-EM results. We present methods for calculating credible intervals (CIs) for activity uptake in tumors, organs, or other relevant regions that can improve dosimetry models and provide clinicians with quantitative information to assess therapeutic efficacy and toxicity.

We benchmark these algorithms by imaging ^225^Ac-filled phantoms, including a mini-Derenzo phantom to evaluate the imager’s spatial resolution and a mouse phantom to evaluate the activity and uncertainty quantification. We compare images reconstructed using our algorithm with those generated using ML-EM and discuss their differences, including the physical and data-driven justification for hyperparameter selection when using the GPP.

## 2. Methods

### A. The Compact Compton Imager

We use CCI-2 for data acquisition (Fig. 1). CCI-2 consists of two high-purity germanium (HPGe) double-sided strip detectors (DSSDs): an upstream detector (scatterer) and a downstream detector (absorber). However, *γ*-ray scatter and absorption may occur in either detector. Each crystal has 37 horizontal strips (HS) on one side and 37 vertical strips (VS) on the other, of which 32 strips on each side are connected to two CAEN VX2745B digitizers for a total of 128 available input channels. The outermost strips covering the edge of the crystal are not read out. Interactions leading to electron and hole clouds generate a pair of signals on one HS and one VS, defining the horizontal and vertical position of the interaction. Additionally, a guard ring surrounds the strips and mitigates non-linear surface effects. Each strip has a 2 mm pitch, giving the system a 2×2 mm^2^ pixel size. Further information on the CCI-2 hardware is found in (12).

**Fig. 1.**
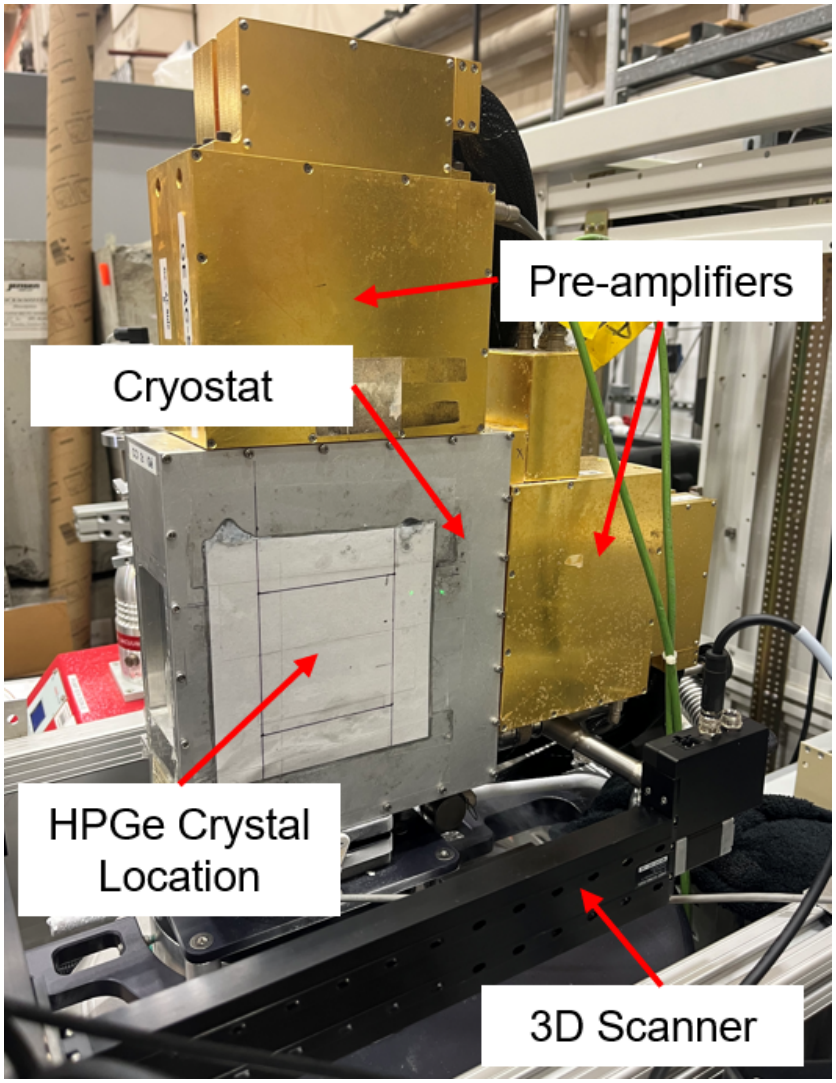
Labeled photograph of the Compact Compton Imager, with the 3D actuator used for sensitivity mapping.

The *γ*-ray depth of interaction (DOI) is found using the timing of the simultaneous signals induced on the HS and VS. DOIs are calculated from a linear fit of the difference in triggered timestamps, calibrated by scanning the crystal with a fan beam at a known step size. We estimated the DOI resolution to be 2 mm FWHM. The camera energy resolution is approximately 0.5% at energies of interest (≈40-400 keV). The energy was calibrated and the energy resolution was characterized using ^133^Ba, ^241^Am, and ^137^Cs point sources. We only accept *γ*-ray interactions that trigger one HS and one VS, and so reject interactions that induce charge sharing among multiple strips (16).

There are several dead or degraded strips that do not provide useful information on detected interactions, such that only 15, 24, 25, and 28 are used out of the 37 available HS scatterer, VS scatterer, HS absorber, and VS absorber strips, respectively. This reduces the system sensitivity by about 87%, which is acceptable for this paper, as the reduced sensitivity can be offset by extending the measurement time.

### B. Compton Cone Construction

An emitted *γ* ray can undergo a single Compton scatter followed by a photoelectric absorption. Compton imaging uses the deterministic relationship between photon scatter angle and energy deposition to get directional information from the two interactions. This relationship is given as:

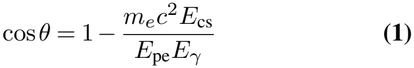

where *θ* is the scatter angle, *m*_*e*_*c*^2^ is the rest energy of an electron (511 keV), *E*_pe_ is the measured energy deposited in the photoelectric absorption, *E*_cs_ is the measured energy deposited in the Compton scatter, and *E*_*γ*_ is the known energy of the incident *γ* ray.

The measured *θ*, scatter interaction position, and absorption interaction position determine a Compton cone (CC) that describes the relative probability of the incident *γ* ray having been emitted from each voxel in a field of view (FOV). Uncertainties in the cone axis and in the opening half-angle mean that the 2D conical surface is blurred into a 3D distribution. Conventionally, the angular resolution used in CC construction is either a measured hyperparameter (12) or encoded into a look-up table (11). However, the angular resolution spatially varies in the camera’s near field (17) and degrades when approaching the active crystal volume due to the finite position resolution, which is not considered by either of these methods.

Hence, we use a new model to calculate the expected event rate for each voxel (18). The model includes three contributions to the blurring of the geometrical CC (Fig. 2). First, the CC axis is blurred by the spatial resolution of the system as it is defined by the vector from the position of the *γ*-ray absorption to its scatter ***α***. This blurring worsens when the event lever arm ∥***α***∥_2_ is small. Next, the vector from the cone vertex to a FOV voxel ***β*** is blurred by the finite voxel size. However, the distance from the FOV to the active crystal volume is sufficiently large (*>* 5 voxel widths) that it does not meaningfully blur the CCs. Finally, the cone half-angle *θ* is blurred by the detector energy resolution and Doppler broadening of the Compton scatter.

**Fig. 2.**
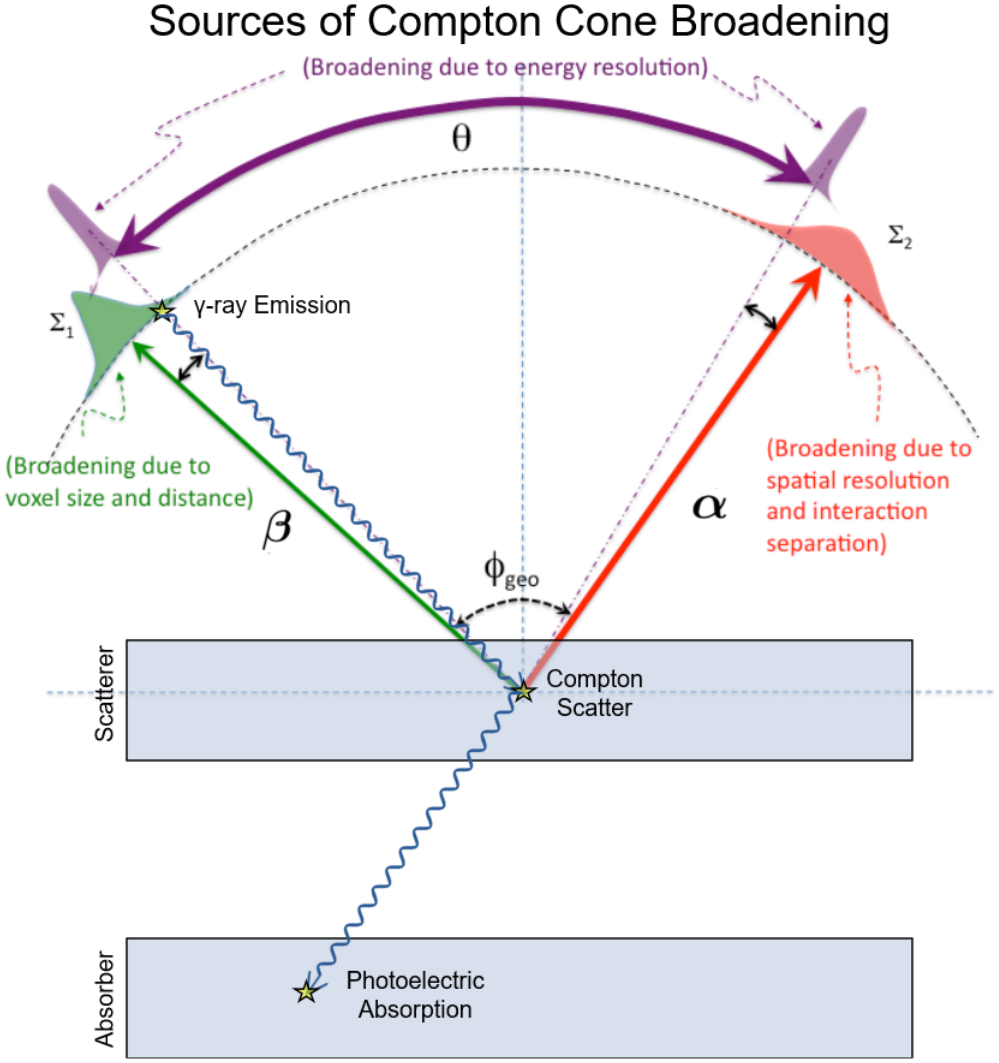
2D representation of sources of blurring in Compton cones. ***α*** is the cone axis and is blurred by the interaction position resolution and interaction separation distance. ***β*** is the vector from the cone vertex to the voxel and is blurred by voxel size and distance. *θ* is the Compton scatter angle and the cone half-angle and is blurred by the finite energy resolution and Doppler broadening. Finally, *ϕ*_*geo*_ is the geometric angle between the vectors ***α*** and ***β***. Adapted with permission from Gunter et al. (18).

The CC, or the response to event *i* at a voxel *j*, is:

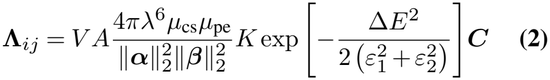

where *V* is the voxel volume, *A* is the *γ*-ray attenuation fraction, *λ* is the interaction position resolution, *μ*_cs_ is the Compton scatter attenuation coefficient at *E*_*γ*_, *μ*_pe_ is the photoelectric absorption attenuation coefficient at *E*_pe_, *K* is the Klein-Nishina weighting factor at scatter angle *θ* for *E*_*γ*_, Δ*E* = *E*_*γ*_− *E*_cs_ −*E*_pe_, *ε*_1_ is the energy resolution at *E*_cs_, *ε*_2_ is the energy resolution at *E*_pe_, and ***C*** is the geometric event rate (the event rate if all other factors were unity) which encodes the angular probability distribution of the blurred cone surface. ***C*** and (2) are derived in (18).

There are two possible interaction sequences: a direct sequence in which the Compton scatter occurs in the scatterer and the absorption in the absorber; and an indirect sequence in which the Compton scatter occurs in the absorber and the absorption in the scatterer. We consider both sequences, such that the CCs from paired interactions 1 and 2 are stored in the system matrix ***A*** as:

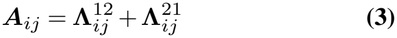

where 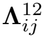 and 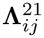 are calculated using (2) and refer to the direct and indirect sequences, respectively.

### C. Compton Coincidence Selection

We accept only Compton scatter/photoelectric absorption interaction pairs, each of which induces signals on one HS and one VS, for a total of two HS signals and two VS signals per pair. Further measured signals due to charge sharing, multi-scatter sequences, random coincidences, or other processes cause the sequence to be rejected to minimize incorrectly constructed CCs. We also apply an energy cut such that only *γ*-ray interactions *>* 40 keV are accepted to remove transient (19) or noisy signals. We also reject *γ*-ray interactions that deposit more than 440.5 keV to minimize effects from downscattered and background photons.

We then apply thresholds to filter low-resolution events. First, only events with ∥***α***∥_2_ *>* 14 mm are accepted, which removes 60% of the total events but greatly reduces cone axis blurring (12). We also only accept events with scatter angle cos *θ >*−0.8, as the angular uncertainty for the removed events is very high. This cut allows about 99% of events to pass (18).

### D. Image Reconstruction Algorithms

Conventional Compton imaging uses list-mode maximum-likelihood expectation-maximization (ML-EM) (20, 21), which is an iterative reconstruction algorithm defined as:

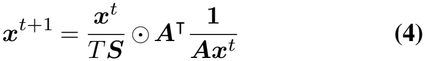

where *T* is the measurement time, ***S*** is a vector containing the system sensitivity to the FOV, ***x*** is a vector describing the image, and *t* refers to the *t*th iteration. Note that the system matrix is defined by the measured list-mode data ***y***. ML-EM minimizes the negative-log-likelihood (NLL), which is defined up to a constant as:

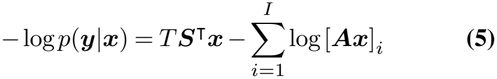

where *I* is the number of CCs in the system matrix (21, 22). In practice, a fully converged solution is sensitive to noise, so ML-EM requires early stopping conditions (21, 23). Note that non-negativity is guaranteed for any choice of ***x***^*t*=1^⪰ 0. When ML-EM is used in this paper, we choose the number of iterations that produces what we judge to be the best qualitative image.

We instead find the maximum *a posteriori* (MAP) solution to perform image reconstruction. The posterior is defined using Bayes’ rule:

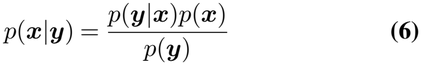

where *p*(***x***| ***y***) is the posterior, *p*(***x***) is the prior, and *p*(***y***) is the marginal likelihood. The MAP solution is defined as:

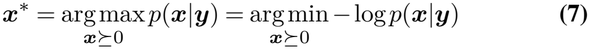

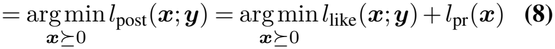

where *l*_post_(***x***; ***y***) = −log *p*(***x***| ***y***) is the posterior loss, *l*_like_(***x***; ***y***) = −log *p*(***y***| ***x***) is the likelihood loss, and *l*_pr_(***x***) = −log *p*(***x***) is the prior loss.

The image vector ***x*** is governed by a latent variable ***ξ*** and an inverse link function, such that ***x*** = *f* ^−1^(***ξ***). Additionally, the prior over ***ξ*** is a zero-mean Gaussian process, such that:

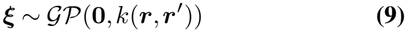

where the covariance function *k*(***r, r***^′^) is a user-chosen kernel. We choose the square-exponential kernel (15), defined as:

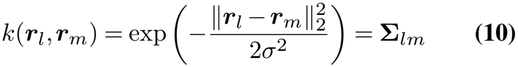

where ***r***_*l*_ and ***r***_*m*_ are vectors containing the coordinates of image voxels, *σ* is a hyperparameter defining the characteristic correlation length between voxels in the image space, and **Σ** is the covariance matrix of the Gaussian process. We exploit the Kronecker structure of the covariance matrix, which arises from the Cartesian image space and factorable kernel, for computational efficiency (24). Rather than directly specifying *p*(***x***), we reformulate the optimization in latent space, such that the prior is:

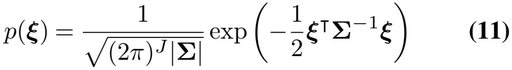

where *J* is the number of voxels in the image vector. The inverse link function is defined as:

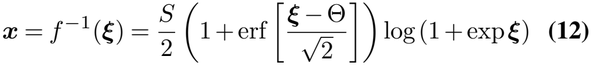

where *S* is a hyperparameter that defines the range of reasonable voxel activities and Θ is a hyperparameter that controls the mean prior activity.

As the marginal variance in latent space is unity, the inverse link function defines the prior variance, mean, and skewness in activity space. The chosen inverse link function satisfies some important properties. It is continuous, non-negative, and monotonically increasing, which are necessary to use gradient-based optimization and guarantee physically permissible images. Additionally, the error function gate means that activity rapidly approaches zero when ***ξ*** *<* Θ, which allows the prior to represent sparse activity distributions. Finally, the inverse link function becomes approximately linear when ***ξ*** *>* Θ, which corresponds to the higher activities that are typically of interest. This final property is desirable for the Laplace Approximation, which is discussed in Section 2.E.

These properties are demonstrated in Fig. 3, which shows the inverse link function and activity-space prior for an example experiment that corresponds to a cuboid 20×20×20 mm^3^ phantom filled with 3 Bq mm^−3^ solution in a 100 ×50×50 voxelized space of 1×1×1 mm^3^ voxels. The sampled activity-space prior *p*(***x***) is clearly non-negative. Additionally, the majority of the prior density exists close to both zero and the underlying activity-space prior density function median, *f* ^−1^(0) = 1.5 ×10^−2^ Bq. The inverse link function also becomes approximately linear at *>* 1 Bq, which corresponds to the higher-activity voxels we are interested in. However, it should be noted that this linearity begins to break down for choices of highly sparse imaging subjects, which have very large maximum activity and very small mean activity.

**Fig. 3.**
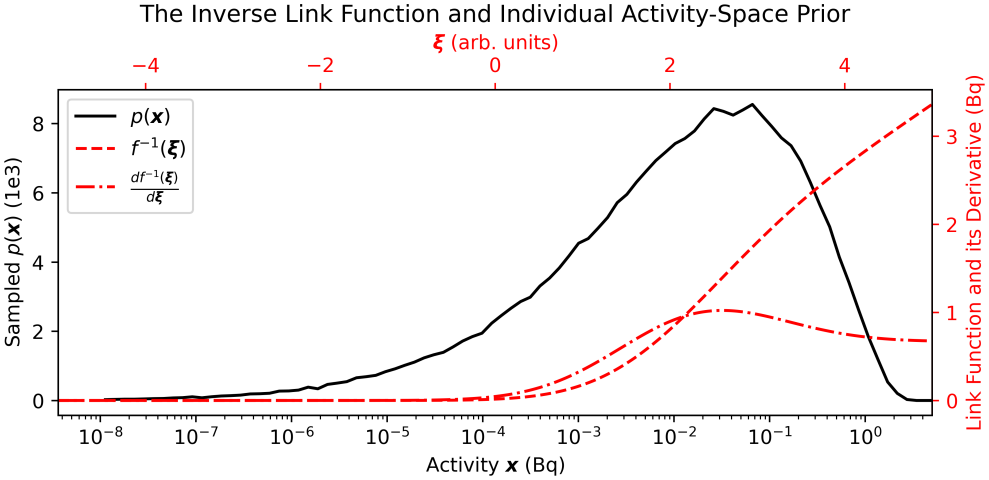
The inverse link function, its gradient, and the resulting activity-space marginal prior for an example imaging experiment (*J* = 250,000 voxels, max activity max ***x***^*\**^ = 3 Bq, mean activity 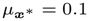 Bq) using physically justified hyperparameters. Note that the marginal prior is estimated by sampling over *J* voxels and is plotted over log-scale bins with decreasing width as activity decreases.

This leads to the following optimization problem:

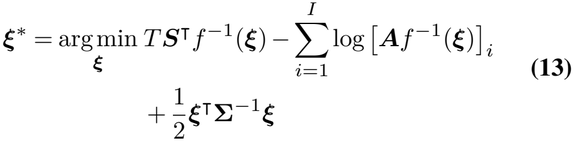

To improve optimization conditioning, we define another latent variable ***ξ***_*w*_ such that:

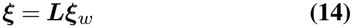

where ***L*** is the Cholesky decomposition of the covariance matrix and **Σ** = ***LL***^⊺^. Substituting (14) into (13) yields the ultimate optimization used to perform reconstruction:

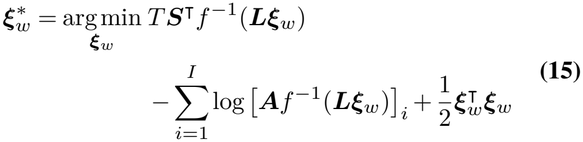

Finally, we perform hyperparameter selection. Θ is defined such that:

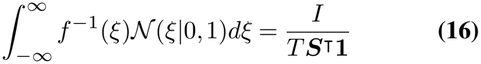

that is, the prior’s marginal mean is equal to an estimate of the mean voxel activity. In practice, this integral is evaluated numerically. Note that (16) depends on the hyperparameter *S*.

*σ* and *S* are physically interpretable and so may be chosen using characteristics of the system and measured data. *σ* is analogous to the spatial resolution in images and ensures that the prior does not attempt to resolve finer features than the system can reliably distinguish. Hence, we may choose *σ* using the system’s angular resolution, which was measured to be 9.5^°^ full-width at half-maximum (FWHM). The spatial resolution worsens as voxels become farther from the detector and so, when physically chosen, *σ* is defined as the worst spatial resolution across the image space, such that:

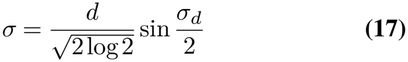

where *d* is the maximum voxel distance from the crystal face and *σ*_*d*_ is the angular resolution FWHM.

*S* is defined by the range of possible activities. Since the prior in latent space is a zero-mean, univariate Gaussian, its characteristic largest value (25) is:

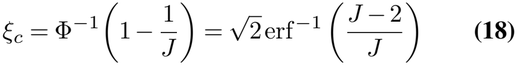

where Φ^−1^ is the normal quantile function. Furthermore, the inverse link function (12) is within 5% of linearity for all ***ξ*** *>* max (3, Θ + 2). Therefore, for large ***ξ***, the inverse link function is approximately *f* ^−1^(***ξ***) ≈ *S****ξ*** and:

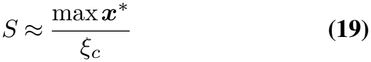

Finally, the maximum image activity is not known before reconstruction and changes depending on the choice of *S*. It is bounded by max 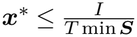, which assumes that all activity originates from the least sensitive voxel in the FOV. However, this bound is a poor choice for most images. Instead, we iteratively choose *S* by performing reconstruction, updating our choice of *S* using (19), and repeating until convergence. Since physical selection of hyperparameters is relatively computationally inexpensive, it is a useful selection strategy for memory-intensive high-event or fine-mesh imaging scenarios where the system matrix is very large. However, care must be taken to ensure that the assumptions concerning the hyperparameters are physically well justified for each particular imaging scenario, as poor assumptions will bias the posterior. For example, (19) may not be a good approximation for highly sparse images with large maximum activity but very low mean activity in which Θ + 2 *> ξ*_*c*_.

Alternatively, data-driven hyperparameter selection is done by maximizing the marginal likelihood (26) using:

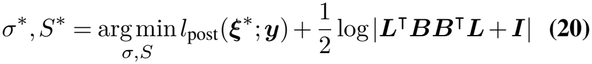

where:

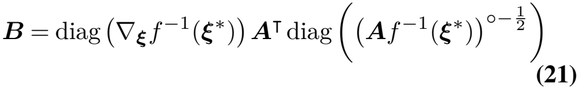

and ***ξ***^*^ is found using candidate hyperparameters *σ* and *S*. (20) follows from using the LA to model the posterior, which will be discussed in Section 2.E. (20) and (21) are derived and more details can be found in (15).

While data-driven hyperparameter selection is rigorous and inherently less vulnerable to user-introduced bias, it is computationally expensive. Hence, it is better suited to less computationally expensive, low-count or coarse-mesh imaging scenarios where the system matrix is small.

### E. Uncertainty Quantification

Unlike early-stopping ML-EM, MAP reconstruction converges to a well-defined posterior mode, which enables methods for uncertainty quantification such as the Laplace Approximation (LA) (27) and preconditioned Crank-Nicolson Markov Chain Monte Carlo (pCN-MCMC) (28). The LA uses a second-order Taylor expansion to model the posterior as a multivariate Gaussian about the MAP solution, such that:

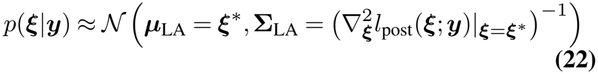

where ***μ***_LA_ and **Σ**_LA_ refer to the mean and covariance of the approximation, respectively. **Σ**_LA_ is equivalent to the inverse Hessian of the loss function, which is well approximated by the generalized Gauss-Newton matrix (29) such that:

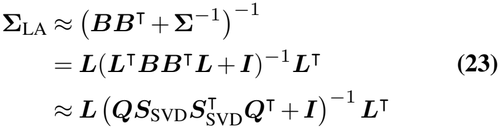

where ***Q*** and ***S***_SVD_ arise from randomized singular-value decomposition (30), such that ***L***^⊺^***B*** = ***QS***_SVD_***V*** ^⊺^. This decomposition avoids instantiating the entire Hessian and exploits the low rank of ***L***^⊺^***B*** (15). We can also calculate the covariance only for regions of interest (ROI) within reconstructed images, which is expressed as:

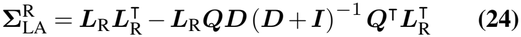

where ***L***_R_ refers to the rows of the GPP Cholesky decomposition corresponding to the ROI and 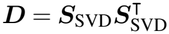. We sample the resulting multivariate Gaussian to probe the posterior over the ROI.

While the LA is computationally efficient, it struggles to represent non-Gaussian posteriors (31, 32). MCMC avoids this issue by directly sampling the posterior. pCN-MCMC is an MCMC algorithm that is designed to accelerate sampling from posteriors with Gaussian priors (28). We begin from the posterior mode, ***ξ***_0_ = ***ξ***^*^, and propose a sample using:

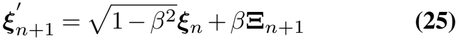

where *n* refers to the *n*th sample, *β* is a user-chosen sample step size, and **Ξ**_*n*+1_ is a sample from *N*(**0, Σ**) (15, 28). The acceptance probability is given by:

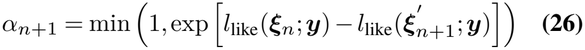

Finally, a scalar *Z*_*n*+1_ is drawn from a uniform distribution on [0, 1], and the next sample in the chain is chosen by:

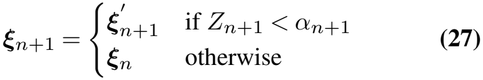

While there is no theoretically optimal choice of *β* for pCN-MCMC, we empirically choose it such that approximately 25% of proposed samples are accepted (28). This process generates a Markov chain sampled from the posterior.

We use the LA and pCN-MCMC to analyze ROIs and report 95% equal-tailed CIs on their summed activity.

### F.Sensitivity Characterization

We measured the system’s sensitivity to the 440.5 keV *γ* ray (*B*_*γ*_ = 25.9%) using a 342 nCi ^225^Ac vial in secular equilibrium with ^213^Bi by calculating the ratio of detected events to the number of emitted 440.5 keV *γ* rays. The FOV activity was sampled every 10 mm in the x-, y-, and z-dimensions across a Cartesian grid spanning the whole FOV for 11×6×6 measurements. The first sample was completed over 20 minutes, and subsequent samples extended to account for the ^225^Ac decay, such that the source emitted about 4 million 440.5 keV *γ* rays during each measurement. To contribute to the sensitivity, a detected scatter/absorption event pair must pass all filters described in Section 2.C. The single-detector-head sensitivity is interpolated using a Gaussian Process Regression (GPR) (26) and is rotated and summed to mimic a multi-detector-head system (Fig. 4). Voxels outside of the interpolated GPR map are extrapolated using an inverse power law:

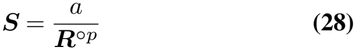

**Fig. 4.**
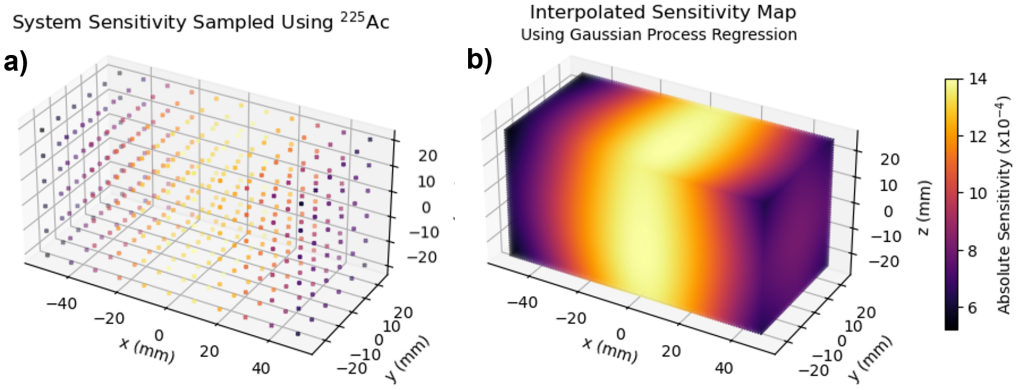
(a) The sampled CCI-2 sensitivities. Samples have equal 10 mm Cartesian spacing. Samples are taken using one detector head and rotated and summed to mimic a four-detector-head system. (b) The sensitivity map interpolated using Gaussian Process Regression.

where ***R*** is the voxel distance from the scatterer face and *a* = 0.0193 and *p* = 1.07 are empirically fit constants.

### G. Activity Quantification

We quantify the summed activity in image ROIs. We use k-means clustering to find ROI cluster centers and assign each image voxel to the closest center. The number of clusters is manually chosen as the number of distinguishable features in reconstructed images. We observe activity that accumulates in the edges of the image as a result of a known Compton imaging artifact (33). We redistribute the activity found in a 7-mm border around the FOV to the rest of the image, such that:

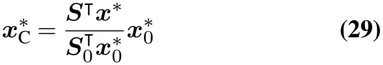

where 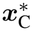 is the corrected non-border image, and ***S***_0_ and 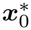 refer to the sensitivity map and reconstructed image excluding the 7-mm border from the edge of FOV.

We then remove voxels below a threshold of 2.5% max 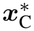 and calculate the mean ROI activity concentration in the remaining voxels using:

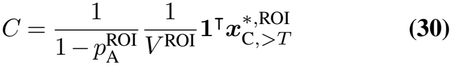

where 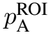 is the photon attenuation fraction found using Geant4 simulation, *V*^ROI^ is the true feature volume found using a computed tomography (CT) scan of the imaging subject, and 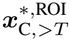 is a vector containing the artifact-corrected voxels within the ROI that are above the 2.5% activity threshold. We report a recovery coefficient (RC) for each feature, which is defined as the ratio between the mean reconstructed activity concentration and the true concentration.

### H. Imaging Experiments

We image two phantoms filled with a constant-concentration solution of actinium(III) nitrate [^225^Ac]Ac(NO_3_)_3_ in water.

#### H.1. Mini-Derenzo Phantom

We designed and 3D-printed a Derenzo phantom containing four sets of cylindrical rods, each with a length of 5 mm and diameters of 6, 5, 4, and 3 mm (Fig. 5). Each set contains three rods arranged in a triangular pattern. The rods are connected by fill capillaries which contain 2.2% of the total activity. The solution activity concentration is 68.8 kBq cm^−3^, which gives an average total activity of 23.2 kBq over the measurement. The phantom was scanned for 224 hours in a single bed position parallel to the face of the detector with its center located 23 mm away from the front face of the scatterer. Some image voxels extend into the cryostat and their sensitivities cannot be interpolated using the GPR map (Fig. 4) and so are extrapolated using (28).

**Fig. 5.**
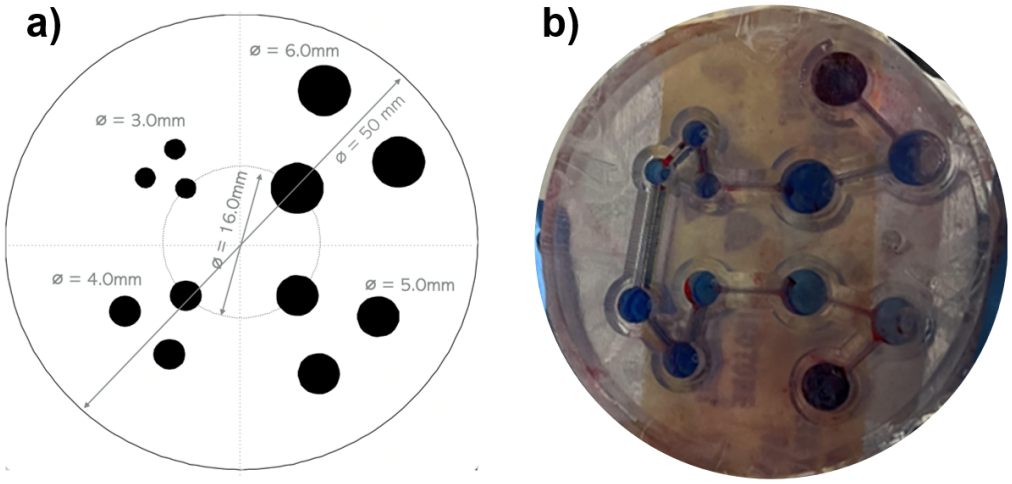
Ground truth for the ^225^ Ac-filled mini-Derenzo phantom, including (a) a technical drawing of the phantom, and (b) a photo of the filled phantom.

850,000 Compton events are detected over a 44×44×9 mm^3^ voxelized image space with 1×1×1 mm^3^ voxels, resulting in a system matrix with dimension 850,000 × 17,424 and a data volume of 110 GB. Hence, we choose hyperparameters via the physical interpretation as the system matrix is large.

The hyperparameters are chosen as *σ* = 1.9 mm and *S* = 52 Bq. This image is compared to the one obtained using standard ML-EM with 1,000 iterations.

We calculate the peak-to-valley ratio (P/V) over line profiles of the 3 mm reconstructed rods, defined as:

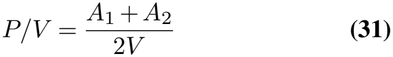

where *A*_1_ and *A*_2_ are the rod amplitudes along the profile and *V* is the minimum activity between the two rods.

We also report a separation figure-of-merit (FOM), defined as:

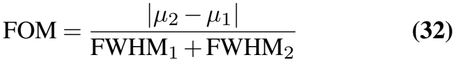

where *μ*_1_, *μ*_2_, FWHM_1_, and FWHM_2_ are the means and FWHMs of normal distributions fit to the rod profiles. Finally, we estimate the image SNR using:

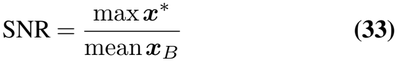

where ***x***_*B*_ is a vector containing only FOV voxel activities that do not correspond to a physical feature.

#### H.2. Mouse Phantom

We image a commercial mouse phantom (BIOEMTECH, Greece) with four cavities that are filled and then sealed, which will be referred to as the Bottom Tumor (BT), Right Kidney (RK), Left Kidney (LK), and Top Tumor (TT) (Fig. 7). They have volumes of 202.1 mm^3^, 323.4 mm^3^, 337.0 mm^3^, and 137.7 mm^3^, respectively. The ground truth that we benchmark the qualitative reconstruction against is shown in Fig. 6.

**Fig. 6.**
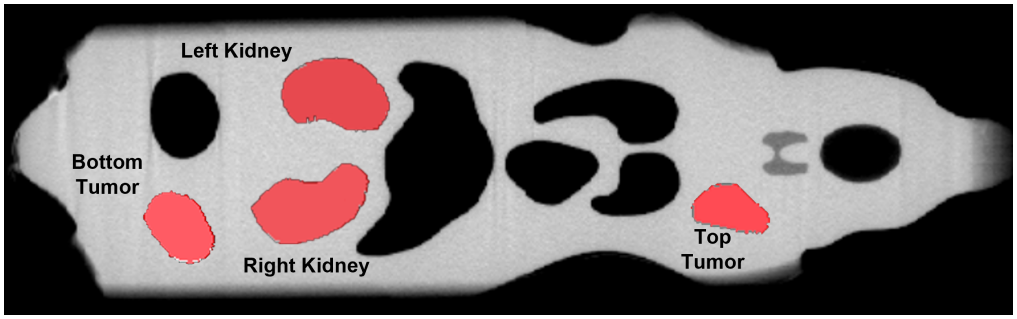
Ground truth for the mouse phantom overlaid on a CT of the empty phantom. Filled cavities are colored in red. The true activity concentration is 7.28 kBq cm^*−*3^.

**Fig. 7.**
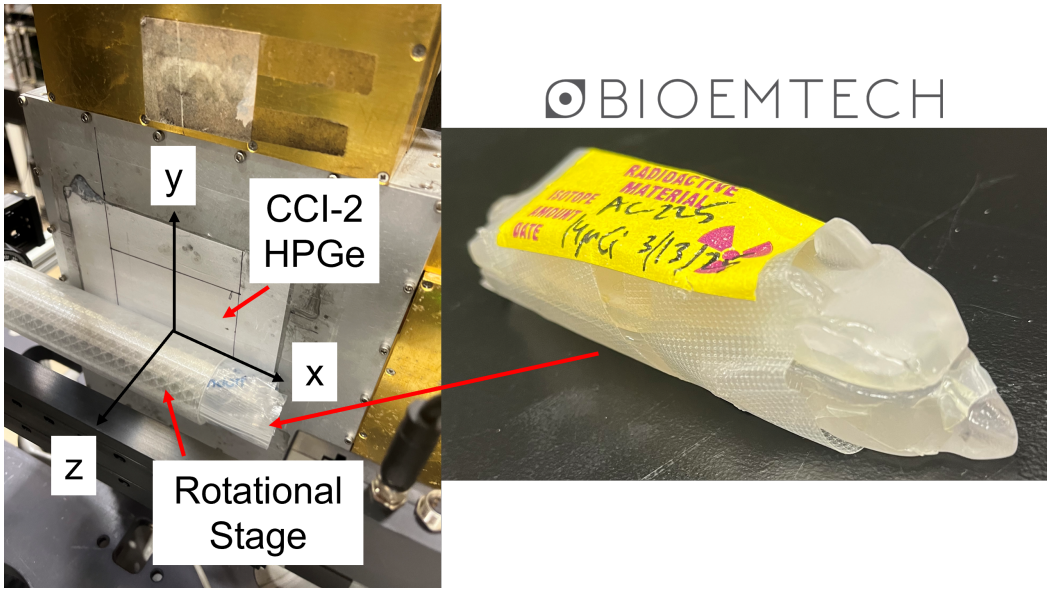
Experimental setup for image reconstruction of the ^225^ Ac-filled mouse phantom. Note that the experiment is performed several months after the fill date written on the phantom.

The ^225^Ac activity concentration at the time of the experiment is 7.28 kBq cm^−3^ for a total of 7.28 kBq. Data were acquired at four projections, each taken over a 1-hour acquisition time. Each projection is longitudinally rotated by 90^°^ relative to the previous projection using a static rotational stage (Fig. 7) as a surrogate for a 1-hour measurement using a four-detector-head system. The center of the phantom is placed 46 mm away from the front of the scatterer and all image voxels lie within the GPR sensitivity map (Fig. 4). As the system matrix is sufficiently small (17,905 ×250,000 elements or ≈33 GB), we use data-driven hyperparameter selection (20), such that *σ* = 5.47 mm and *S* = 131 Bq, and compare with standard ML-EM with 250 iterations.

We estimate the attenuation at each feature by simulating a 440.5 keV point source within each of the four filled cavities in Geant4 (34–36). The filled mouse phantom was CT-scanned using a VECTor4CT (MILabs, The Netherlands) and voxelized into a binary mask. This mask was imported into Geant4 and modeled as acrylic (“G4_Plexiglass”). The phantom was surrounded by four scatter/absorber HPGe crystal pairs with dimensions matching those described in Section 2.A to mimic the four projections discussed above. The number of 440.5 keV *γ* rays incident on HPGe crystals from 100,000 isotropic emissions with and without the phantom present was measured to estimate the attenuation fraction at the BT, RK, LK, and TT. The attenuation fraction at these four features was found to be 10.8 ± 0.8%, 12.0 ± 0.7%, 12.5 ± 0.7%, and 10.3 ± 0.7%, respectively.

## 3. Results

### A. Mini-Derenzo Phantom

Maximum intensity projections (MIPs) of the mini-Derenzo phantom from a coronal and transverse view, as well as line profiles across the 3 mm rods, are shown in Fig. 8. Reconstruction using ML-EM took 10.3 s per iteration, or about 172 min per 1,000 iterations, and using the GPP took 182 min. A quantitative analysis of the 3 mm rod resolvability is summarized in Table 1. The ML-EM and GPP images have SNR values of 89.3 and 128, respectively.

**Table 1.** 3 mm Rod Resolvability Metrics.

| Metric | Profile 1 | Profile 2 | Profile 3 | Mean |
|---|---|---|---|---|
| ML-EM P/V | 2.67 | 4.59 | 3.89 | 3.71 |
| GPP P/V | 16.90 | 13.70 | 16.70 | 15.77 |
| ML-EM FOM | 1.58 | 1.91 | 1.82 | 1.77 |
| GPP FOM | 2.29 | 2.45 | 2.57 | 2.44 |

**Fig. 8.**
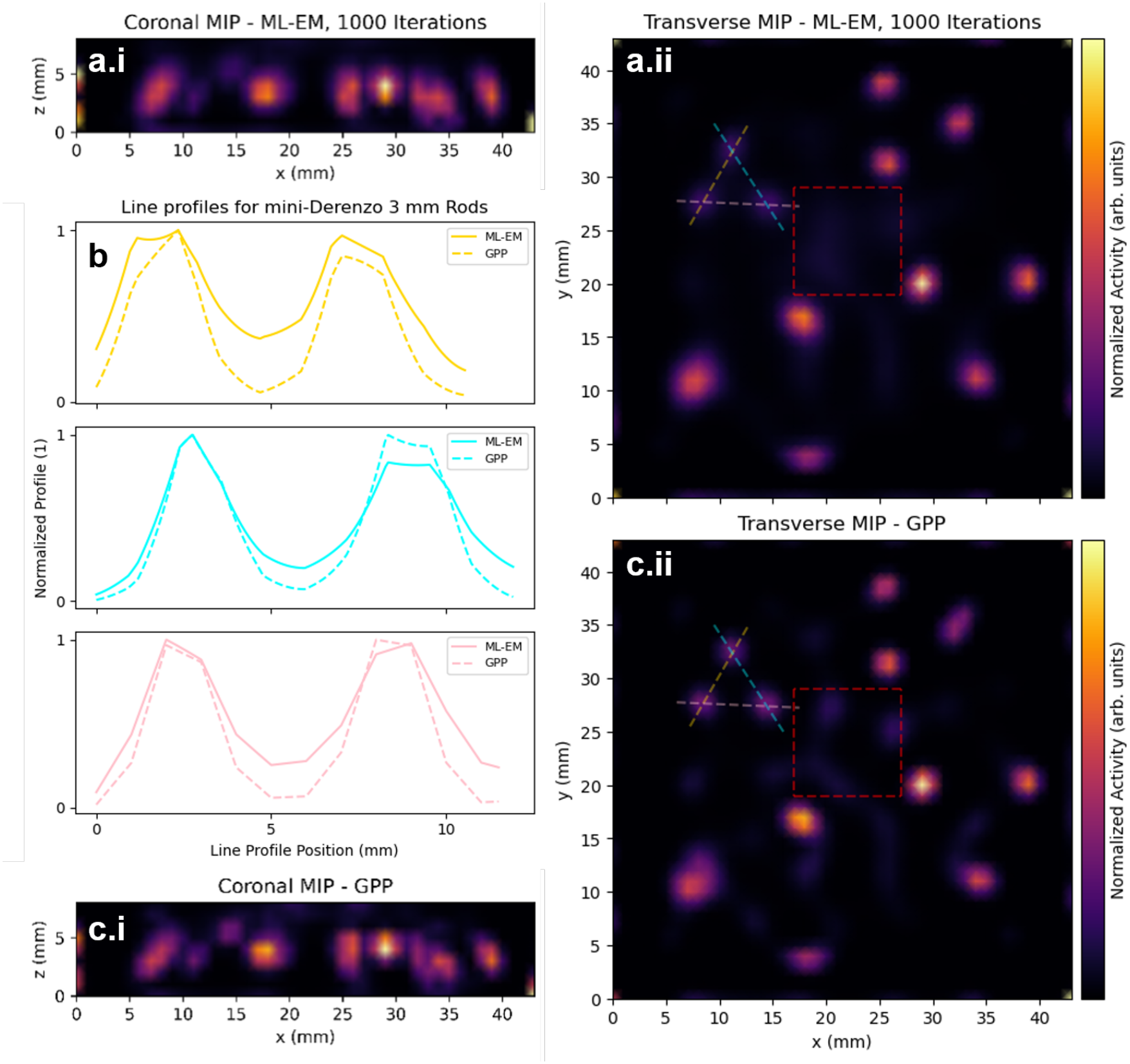
Results for the mini-Derenzo phantom, including (a) the reconstructed ML-EM image after 1,000 iterations, (b) normalized line profiles across the 3 mm rods using both algorithms, and (c) the reconstructed MAP image using the GPP. Images shown include (i) a coronal and (ii) a transverse MIP of the phantom. The line profile colors correspond to those shown in (b). The red box in a.ii and c.ii encloses the featureless voxels used to estimate the image SNR (33).

### A. Mouse Phantom

Fig. 9 shows MIPs of the reconstructed mouse phantom using GPP and ML-EM from transverse and coronal views. Additionally, they are overlaid onto co-registered CT scans of the filled mouse phantom. Activity and uncertainty quantification results are presented in Table 2, including both the MAP results in the reconstructed images and the median summed activity found using uncertainty quantification.

**Table 2.** Activity and uncertainty quantification for the ^225^ Ac-filled cavities in the mouse phantom.

| **Activity Concentration** (Median<sup>97.5%</sup><sub>2.5%</sub> kBq cm<sup>−3</sup>) |  |  |  |  |
| True Concentration: 7.28 kBq cm<sup>−3</sup> |  |  |  |  |
| ROI | GPP<br>[RC] | ML-EM<br>[RC] | LA | pCN-MCMC |
|---|---|---|---|---|
| Bottom Tumor | 6.95<br>[0.96] | 7.96<br>[1.09] | 8.74<sup>11.6</sup><sub>7.03</sub> | 8.53<sup>10.3</sup><sub>6.81</sub> |
| Right Kidney | 7.05<br>[0.97] | 7.75<br>[1.06] | 8.76<sup>10.8</sup><sub>7.39</sub> | 8.10<sup>9.35</sup><sub>7.00</sub> |
| Left Kidney | 6.88<br>[0.94] | 6.72<br>[0.92] | 8.28<sup>10.1</sup><sub>7.18</sub> | 6.97<sup>7.83</sup><sub>6.03</sub> |
| Top Tumor | 4.69<br>[0.65] | 4.71<br>[0.65] | 5.86<sup>7.86</sup><sub>4.73</sub> | 5.19<sup>6.00</sup><sub>4.33</sub> |

**Fig. 9.**
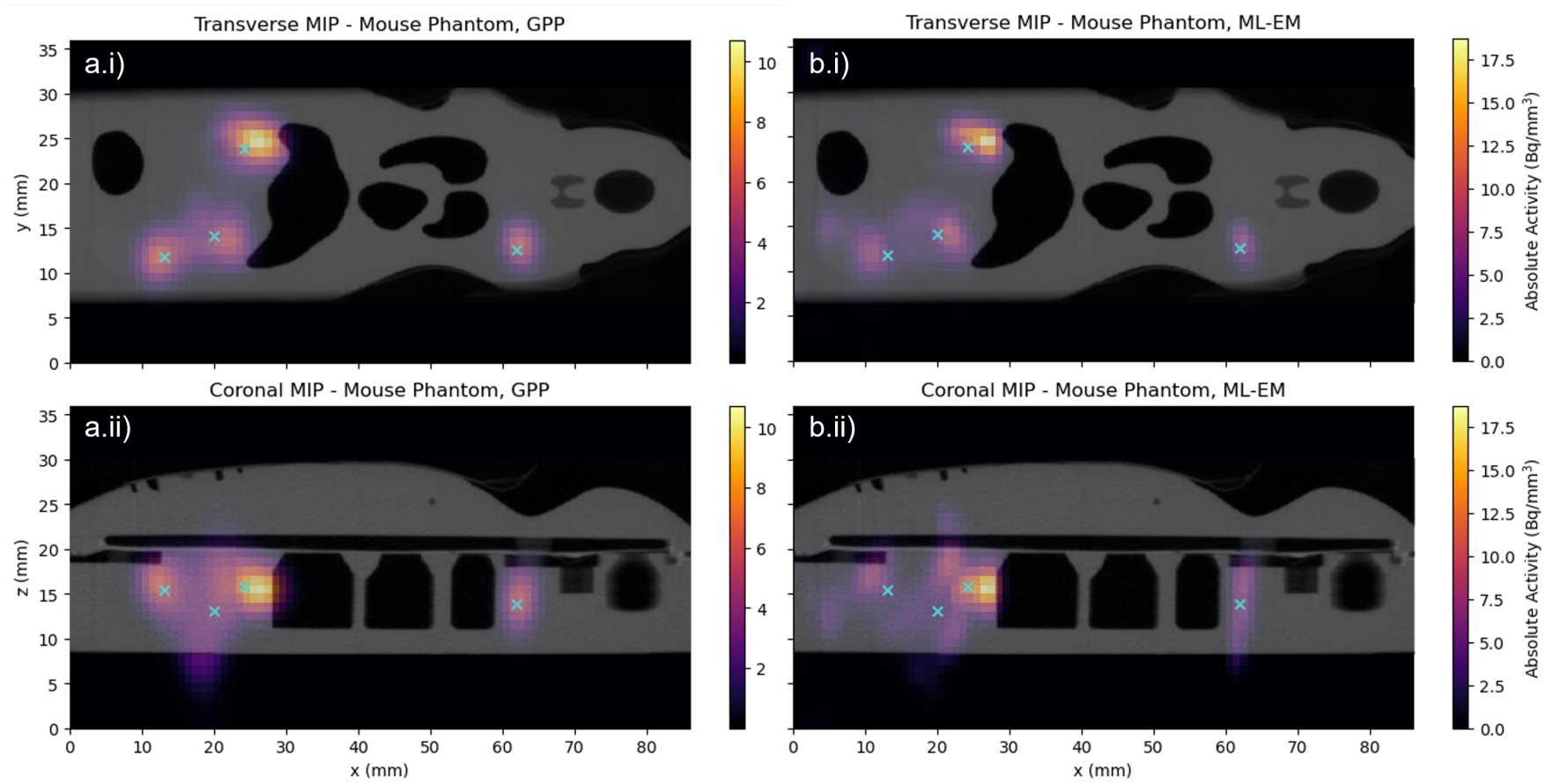
Results for the mouse phantom, reconstructed using (a) the GPP and (b) ML-EM after 250 iterations. Images shown include (i) a transverse MIP of the phantom and (ii) a coronal MIP of the phantom. The k-means cluster centers of the ROIs for summed activity quantification are marked in cyan.

## 4. Discussion

We first discuss the mini-Derenzo phantom experiment. Qualitatively, there are clear improvements when using the GPP compared to no-penalty ML-EM. First, the activity profiles of the 3 mm rods are more consistent with the other rod sets. While the GPP image appears noisier in Fig. 8c.ii, this is actually due to the broadened activity distributions. Since the activity is more concentrated in a few voxels in the ML-EM image, the colorbar range is larger. Hence, noise of the same magnitude appears less prominent in the ML-EM image. This is confirmed as the GPP improves the image SNR by 43%. Additionally, the visible artifacts in Fig. 8a.ii and 8c.ii can be seen to exist only in the final few layers of voxels in Fig. 8a.i and 8c.i. Finally, rod discrimination clearly improves when using GPP (Fig. 8b). This is quantified in Table 1, where the average P/V ratio improves by a factor of 4.25, and the separation FOM improves by 38%.

The GPP also removes the need for early stopping conditions and enables justified hyperparameter selection. When using ML-EM, there is an inherent trade-off as increasing the iteration number can resolve smaller features but can also amplify noise (37, 38). As the GPP induces stable convergence, it avoids this issue entirely.

We can successfully image the mini-Derenzo phantom and discriminate between all rods using both no-penalty ML-EM and the GPP (Fig. 8). Hence, we report that CCI-2 can achieve a transverse *<* 3 mm spatial resolution under high-statistics scenarios. Despite using only one measurement from one camera point of view, we are also able to represent some of the 3D structure of the phantom (Fig. 8a.i and c.i). While the structure of CCs means that the depth resolution of single-head Compton imaging is worse than the transverse resolution, we conclude that there is sufficient parallax to estimate the depth position of the phantom. Furthermore, depth resolution can be improved by introducing one or more rotated detector heads. Imaging could be further improved by probing the system sensitivity directly within the mini-Derenzo FOV rather than relying on extrapolation, though this would necessitate placing point sources inside the cryostat.

Finally, reconstructions using 1,000-iteration ML-EM and the GPP both take about 3 hours with a 12th Gen Intel Core i9-12950HX (2.30 GHz) CPU and 128 GB of RAM. However, the runtime can vary for ML-EM in different experiments or stopping conditions, depending on the number of iterations.

We now discuss the results from the mouse phantom experiment. First, we note that the hyperparameters chosen using marginal-likelihood maximization are not the same as if they were chosen using physical justification. Since the smallest feature in the image is larger than the image spatial resolution, *σ* is fit to the size of that feature. Additionally, *S* exceeds the image maximum because the broad activity distributions contain many voxels with activities close to the maximum. This demonstrates how data-driven hyperparameter selection is inherently more rigorous than using physical justification as it avoids the assumptions discussed in Section 2.D.

Qualitatively, the camera is able to locate the four filled cavities using both ML-EM and GPP (Fig. 9). However, the ML-EM image suffers from artifacts and there is significant blurring in both images. This is likely due to slight misalignment of the phantom’s axis of rotation between measurements. Indeed, sub-degree misalignment can lead to mm-scale displacement of the mouse phantom cavity between measurements. This may also contribute to some of the artifacts that manifest in Fig. 9b. Additionally, there is significantly reduced streaking in the Top Tumor in the GPP image. Hence, the GPP leads to a mixture of artifact reassignment, where the artifacts are merged with real features in the image, and blurring, where the artifacts are spread out by the prior.

Quantitatively, the ROI sums are improved by the GPP, with the ML-EM image having an average RC deviation from unity of 0.145 and the GPP image having an average of 0.120 (Table 2). We also note that the activity in the ML-EM features is typically greater than in their GPP counterparts. This is due to the GPP diffusing more activity into the tails of each hotspot as well as into the diffuse activity background.

However, both images are point estimates that supply limited information on their own. Uncertainty quantification provides context to better interpret images, allowing clinicians to verify the significance of specific features and whether they arise from true signals or are artifacts of noise. Furthermore, it can potentially inform treatment decisions that balance the desired therapeutic effect against toxicity to healthy tissues (39). In radiation therapies, the administered dose is constrained by the dose delivered to healthy tissues, which limits the dose delivered to tumors. Uncertainty quantification can better inform models for dose absorbed by healthy tissues, allowing clinicians to avoid conservative estimates when ensuring compliance with established dose limits.

The ground truth is included within the 95% CI for all features but the Right Kidney when using the LA and all but the Top Tumor when using pCN-MCMC. However, there are some points to consider. First, we note that the LA 95% CI does not contain and is above the GPP MAP solution for all four features. This arises from the residual non-linearity of the inverse link function. For the choice of hyperparameter *S* = 131 Bq, the second derivative of the inverse link function is positive at activities of interest. Hence, the inverse link function transforms the symmetrical LA into a positively skewed and non-Gaussian approximation of the posterior. This is particularly an issue when considering the sum of many voxels, as the positive skew compounds across samples and biases the summed activity estimate. This does not mean that the LA is not useful or not reflective of the posterior, but it must be considered when interpreting results. Indeed, the LA is particularly useful in high-event-rate or fine-mesh imaging scenarios where high computational efficiency is needed. For example, drawing 500,000 samples took ∼15 min with the LA and ∼10 days with pCN-MCMC when using the 12th Gen Intel Core i9-12950HX (2.30 GHz) CPU.

As pCN-MCMC directly samples the posterior, it circumvents this issue entirely and is not biased by the non-linearity of the inverse link function. However, the pCN-MCMC CI is significantly below the ground truth for the Top Tumor. This is because pCN-MCMC (and the LA) characterizes posterior uncertainty conditional on the model and cannot quantify systematic model bias without knowledge of the ground truth. This bias arises from aspects of the system model that do not perfectly reflect the true experiment, which include but are not limited to inaccuracies in the CC model, uncertainty in the sensitivity map, misalignment in the phantom rotation, and ROI definitions. Although this and any other physical experiment will always contain bias-inducing systematic uncertainties, these can be mitigated in future preclinical experiments by more robust 3D positioning and rotation systems. Furthermore, the Top Tumor contains the lowest amount of activity and so is the most vulnerable to noise and event source confusion.

However, even in the worst-performing case, the pCN-MCMC 95% CI upper boundary is within 17.6% of the ground truth, which is sufficient to confirm that the feature is real (i.e., not an artifact) and reasonably estimates how much activity can lie within that feature. Furthermore, the bias in the reconstruction would be reduced by using a multi-detector-head system (as would be used in a complete preclinical system) by avoiding manual phantom rotation. Such a system would also greatly increase the sensitivity of the system. A fully functioning (i.e., no unused or dead DSSD strips) four-detector-head system would improve sensitivity by a factor of ∼30 from the increased active detector volume. This improvement means that results similar to those we present in this paper could be achieved in 3.3% of the time, by using 3.3% of the activity, or some combination of the two. For example, a similar number of events as detected during the mini-Derenzo phantom experiment could be achieved in 7.5 instead of 224 hours, in addition to improving the system conditioning. We estimate that the sensitivity could be increased by a further 30% by accepting charge-sharing events, which we did not include in this work since a dedicated calibration is necessary.

Other future work includes testing of these algorithms by imaging subjects with continuous activity distributions, such as gradient-activity phantoms or in vivo mice, which is necessary to evaluate prior-induced bias. There may also be ways to better design the GPP, such as an improved choice of inverse link function that exhibits more linearity or reduces posterior bias, which will be better informed by these experiments. The GPP and associated uncertainty quantification methods discussed here may also be adapted for reconstruction using PET, SPECT, or other imaging modalities.

Additionally, semiconductor DSSDs exhibit behavior that may be exploited for sub-strip interpolation, which can improve the position resolution of the system and therefore the angular resolution of cones and spatial resolution of the camera (19). Finally, engineering improvements in phantom positioning and rotation could reduce the bias in activity quantification and enable rotation of complex phantoms, such as the mini-Derenzo phantom, for improved 3D imaging.

## 5. Conclusions

In this paper, we applied list-mode MAP imaging using a GPP to Compton image reconstruction of ^225^Ac-filled phantoms and compared the results to images reconstructed using ML-EM. Using the GPP enabled stable convergence, removed the need for user-chosen stopping conditions, and required only hyperparameters with physical or data-driven justification. The GPP improved upon the ML-EM rod peak-to-valley ratio by a factor of 4.25 and improved the rod separation figure-of-merit by 38% when imaging a mini-Derenzo phantom. The GPP also improved point estimates for the activity quantification of four ^225^Ac-filled cavities by 17% when imaging a mouse phantom. Additionally, implementing the GPP enabled uncertainty quantification of ROI activities, which revealed the reasonable activity range beyond the point estimate and better explained image discrepancies from the ground truth. Finally, we have identified avenues for future research, which include additional testing using more complex imaging subjects, further refinement of the image reconstruction algorithms, and technical improvements of the camera to improve its resolution and sensitivity.

## ACKNOWLEDGEMENTS

This work was supported by the National Institutes of Health (NIH) under grants R01EB032324 and R21EB037871. The authors declare no conflicts of interest.

